# Defining resource use and retention efficiency across resources and scales

**DOI:** 10.64898/2026.11.27.769663

**Authors:** Yuval R. Zelnik, Giulia Vico, Stefano Manzoni, Riccardo Bommarco

## Abstract

The use and retention of resources such as nitrogen, carbon, and water, in cells, organs, organisms, communities, and ecosystems provide mechanistic insight into their functioning and the matter exchanges with the surroundings. However, inconsistent definitions of resource use and retention efficiency, across organizational levels and temporal scales and often depending on the resource type, hinder comparative analysis and identification of system characteristics determining resource use and retention efficiency. To bring consistency to the usage of resource efficiency metrics, we develop a conceptual framework with four key elements. First, we define system boundaries explicitly by partitioning systems into core and auxiliary compartments, clarifying where inputs enter and where outputs are measured, and how fluxes contribute to each efficiency. Second, we express all efficiencies through a common formulation as dimensionless ratios between output and input fluxes of the same resource, enabling direct comparison across studies. Third, we distinguish three main efficiency aspects: i) *resource growth efficiency*: how much of the resource contributes to biomass increase, ii) *resource extraction efficiency*: how much of the resource is exported from the system, and iii) *resource retention efficiency*: how much of the resource is stabilized within the system. Fourth we link efficiency metrics to temporal scales and organizational levels, providing a structured way to relate short-term physiological processes to long-term ecosystem dynamics. Focusing on carbon, nitrogen, and water, we exemplify how these framework elements – explicit system boundaries, common flux-based definitions, and efficiency aspects – map efficiency metrics onto growth, extraction, or retention processes, and how each efficiency aspect, once defined within a given system context, is associated with specific temporal scales and system compartments, from short-term physiological processes of cells, organs and individuals to long-term community dynamics of communities and ecosystems. The framework provides grounds for advancing cross-disciplinary research and guiding strategies to address sustainability challenges such as climate change, resource scarcity, biodiversity decline, and degraded ecosystems.

## 1 Introduction

Resources, such as nitrogen (N), carbon (C), and water (W), circulate in cells, organs, organisms and ecosystems (Sterner & Elser, 2017). Understanding resource efficiency is a recurring theme in ecology, from how cells, organs and individuals utilize essential resources, to how resource efficiency determines the organization, resilience and productivity in communities of interacting organisms and in entire ecosystems (Jandl *et al*., 2007; Sterner & Elser, 2017). Evaluating resource efficiency goes beyond describing fluxes and losses of a system. It also facilitates comparisons across scales within an ecosystem, and between ecosystems. Moreover, in managed ecosystems, such as agroecosystems and planted forests, the effective use and retention of resources are central to solving pressing environmental and social sustainability challenges such as climate change, biodiversity loss, resource depletion, food security, and environmental degradation from ecosystem management (Ringler *et al*., 2013; Omara *et al*., 2019). This speaks to the need for systems with reduced resource losses, where inputs are retained rather than lost. Indeed, high resource retention is sought to mitigate climate change and resource depletion (Walker *et al*., 2022; Wallace, 2000), but excessive retention can also have negative environmental impacts, such as eutrophication and impaired soil functioning (Erisman *et al*., 2013). Despite the potential of resource efficiencies as metrics to guide sustainable management, efficiency concepts have developed across different contexts and disciplines, with different emphasis on resources, processes, and input-output relationships, making it challenging to relate and compare them across contexts, organizational levels and temporal scales.

Use of resources for the creation of biomass and retention of resources within the system are fundamental processes for the functioning of biological and ecological systems. These processes have been examined through established efficiency concepts in ecology, agriculture, physiology, and related fields, often with different foci depending on the resource and process considered. Efficiencies of energy flows and trophic dynamics, including production and assimilation efficiencies, has long been considered in ecology (Odum, 1969). Measures of resource use and yield have been developed in agriculture (de Wit, 1992). Two concepts of efficiency can be tied to these processes: Resource Use Efficiency (RUE; Hodapp *et al*. (2019)), and Resource Retention Efficiency (RRE; Ernakovich *et al*. (2021)). RUE assesses how effectively resources are converted into biomass, encompassing both internal growth and extractable or harvestable outputs. RRE estimates how well resources are retained, i.e. the conservation and long-term availability of resources within the system. As such, these efficiencies capture different processes but are often conflated under the single term of resource use efficiency.

RUE and RRE are commonly used concepts, but their interpretation and application vary depending on the resource in question making comparisons difficult if not impossible (see Table **??** in Appendix). The efficiency of N, C, and W use are quantified at contrasting organizational levels, and spatial and temporal scales, and are defined by different input-output fluxes. A problem with this literature is the lack of clarity in defining temporal and organizational boundaries and consistency and stringency in the definition of efficiency, hindering comparability and generalization. These inconsistencies make efficiency estimates difficult to interpret across studies, undermining their comparability and limiting the generalizability of findings. There is also often a focus on a specific resource, depending on the field of research. Reviewing the literature, we find that N efficiencies are mostly tied to applications in agricultural ecosystems (Moll *et al*., 1982; Raun & Johnson, 1999); C efficiencies are more often explored in relation to ecological principles, microbial communities, and relatively to entire ecosystems (Manzoni *et al*., 2018; Sinsabaugh *et al*., 2013); W efficiencies are often tied to plant physiology (Condon *et al*., 2004; Lawson & Blatt, 2014), but also to water use in agriculture (Blum, 2005). This heterogeneity highlights the importance of clearly defining temporal and organizational system boundaries and more stringently and consistently defining efficiency metrics to allow for interpreting and comparing efficiencies across resources, organisational levels and fields of research. It also underscores the value of a multi-resource perspective, in which efficiencies of different resources are considered within a common conceptual and quantitative framework, providing a basis for exploring their relationships and potential trade-offs.

Drawing mainly from ecology, agronomy, and forestry, we identify key challenges in defining and comparing resource use and retention efficiencies, highlighting areas of confusion related to resource type, scales, and choice of inputs and outputs. We then discuss principles and assumptions needed for defining and comparing efficiencies. Our framework considers four factors: i) the focal resource (N, C, and W); ii) the organizational level and temporal scale; iii) the system boundaries; and, iv) the different aspects of resource efficiency of growth, extraction, and retention. We discuss how resource type, organizational level, and temporal scale influence which efficiency metrics are most meaningful and how they should be interpreted. We demonstrate with three examples how assessing resource use and retention efficiencies can be put in practice. The examples allow for exploring the roles of time scales and system boundaries when focusing on a single resource, and for contrasting the efficiency metrics across three resources. Finally, we discuss the implications of the framework, summarize the key insights and suggest directions for future research.

## 2 Efficiency definitions

### 2.1 Commonly employed definitions

We reviewed the literature of resource efficiency for N, C and W to assess the most common definitions used so far for RUE and RRE (see Appendix and Table **??** therein).

RUE is commonly defined as the extent to which a system, such as an organ, organism, community, or ecosystem, converts available resources into biomass and other functional outputs (Hodapp *et al*., 2019; Manzoni *et al*., 2018; Congreves *et al*., 2021). In practice, this typically refers to the incorporation of a given resource (e.g. C, N) into biomass, even when biomass is reported in aggregate units such as dry mass, resulting in a range of formulations across the literature. As such, RUE is conceptually the ratio of total resource outputs to total inputs. A high RUE indicates that the system can reach high outputs per unit of resource consumed. If inputs and outputs are expressed in the same currency, e.g. C or N, i.e. if the biomass is intended as the amount of resource transferred, then the resulting RUE is non-dimensional. Despite this conceptually simple definition, in practice, RUE is often defined in other ways. For water and N, it is commonly defined as C output per unit of input of water or N respectively (Blum, 2005; Lawson & Blatt, 2014), thus combining two distinct resources and leading to dimensional values. Alternatively, for practical applications, an N treatment efficiency is often defined as the increase in yield per added fertilizer, using a low or no input case as reference point (Raun & Johnson, 1999; Ladha *et al*., 2005; Fageria & Baligar, 2005)). Using different units makes cross-ecosystem and cross-resource comparisons difficult. These different formulations need to be connected to a more general definition, based on the ratio of total outputs to total inputs of the same resource.

RRE describes the capacity of a system to retain a given resource in the system over long times, relative to the time scale of its acquisition (Ernakovich *et al*., 2021; Hoeft *et al*., 2014). This capacity is often associated with the transformation of the resource into a less available form, i.e. one that is chemically recalcitrant or physically inaccessible. High RRE can reduce losses due to leaching, volatilization and denitrification, potentially enhancing resource retention and, depending on the resource and system context, contributing to long-term sustainability. RRE is less often quantified than RUE. When RRE is explicitly considered, it is typically defined either by the time scale at which materials cycle, i.e. transit or turnover time (Sierra *et al*., 2017), or as the fraction of an input that is kept within the system. Most applications of RRE pertain C when considering long term dynamics in ecosystems, in particular to define the ability of soils to stabilize C over long times (Hua *et al*., 2014; Ernakovich *et al*., 2021; Henson *et al*., 2012; Yan *et al*., 2013; Manzoni *et al*., 2018). N efficiency metrics are rarely used to assess N retention, as research of retention typically emphasizes either quantifying N fluxes among pools, (Johnson *et al*., 2000), or slowly cycling N pools such as mineral associated organic matter (Castellano *et al*., 2012). In contrast, RRE should be defined in a way that is resource-agnostic and comparable to RUE, so that it can help clarify trade-offs between retention and other ecosystem processes.

RUE and RRE are often treated and defined as independent quantities, while in reality they are interrelated (Adingo *et al*., 2021; Shi *et al*., 2022; Manzoni *et al*., 2018). Their relationship depends on how the system boundaries are drawn. For example, no relationship between N use and N retention was found in a long-term empirical grassland experiment (Egan *et al*., 2019). However, because their definitions were based on inconsistent boundaries – N use was assessed within the living subsystem, whereas N retention covered whole-soil N stocks – it remains unclear whether the relationship is absent or obscured. In contrast, microbial C use efficiency was shown to promote retention through accumulation of soil organic carbon, based on consistent boundaries for both the microbial community and the retained carbon pool, which both encompassed the whole soil compartment (Tao *et al*., 2023). In general, we can expect high RUE to reduce RRE if rapid conversion accelerates turnover and losses, although it can also promote high RRE when biomass production contributes to long-term storage. Likewise, high RRE can sustain RUE by maintaining a steady baseline resource supply from the retained resource compartments.

As system boundaries expand to encompass a larger organizational level and temporal scale, the most informative resource efficiency metrics tend to shift accordingly. The focus on growth processes at small organizational levels and short temporal scales (Poorter & Evans, 1998; Sinsabaugh *et al*., 2013; Lawson & Blatt, 2014) often gives way to extraction or retention at larger scales (Moll *et al*., 1982; Hoeft *et al*., 2014; Manzoni *et al*., 2018; Blum, 2005). For instance, the efficiency of W use in a leaf reflects short-term physiological regulation of gas exchange (Medrano *et al*., 2015), while efficiency uses of W and N in an ecosystem integrate plant–soil interactions and management across seasons or years (Blum, 2005; Raun & Johnson, 1999). However, the same terminology and often similar definitions are applied across scales, obscuring the underlying differences in process and time scale, thereby complicating meaningful comparisons among studies.

### 2.2 Key Requirements for resource efficiency metrics

As pointed out above, RUE and RRE are widely used, but their definitions are often context-dependent, to match data availability or address specific questions. While these context-dependent RUE and RRE can answer the questions at hand in each application, they are hard to generalize, making comparisons across systems, organizational levels, and resources difficult. The concept of efficiency is rooted in physics and engineering (Carnot, 1824), where it is ideally a non-dimensional metric bounded between 0 and 1, defined as a ratio of well-characterized flows relative to explicit system boundaries, organizational level, and temporal scale. These features provide a useful basis for interpreting and comparing resource efficiency metrics across contexts. However, inconsistent or narrowly defined efficiency metrics limit the ability to generalize results and draw comparisons across applications. To overcome these limitations, we argue that efficiency metrics should be defined consistently with the processes they capture, using matching inputs and outputs, explicitly specifying organizational levels and temporal scales, and clarifying system boundaries. Deviations from these principles can lead to problems, as detailed next.

#### Well-defined system boundaries

Efficiency metrics needs to be defined relative to explicit system boundaries that specify which fluxes enter or leave the system, and how the system is partitioned into compartments through which matter flows. This ensures clearly interpretable metrics. The efficiency concept is borrowed from physics and engineering, where well-defined input and output fluxes make calculations straightforward. In ecological systems, resource cycles take multiple pathways through mostly open systems with multiple inputs and outputs. It is therefore challenging to define efficiency in ways that best capture ecological dynamics and outcomes, particularly when system boundaries and compartmental structure are left implicit. This issue reflects a fundamental challenge in ecology, of defining the functional boundaries of a system, i.e. determining what is included within the system and what constitutes an external input or output (Strayer *et al*., 2003), because changing the boundary also changes which resource fluxes are counted as inputs and outputs. Inconsistent boundaries limit broad applicability and can give counterintuitive results. For example, fertilizer inputs affect the entire ecosystem (soil and plants), but often only vegetation growth is measured, leading to inconsistent system boundaries and making the resulting efficiency metric ambiguous (Egan *et al*., 2019). In another example, water productivity (biomass production relative to water inputs) is generally defined considering only precipitation during the growth season as input, while water can be supplied by soil water storage in ecosystems with off-season soil recharge or by irrigation during the growing season (Vico & Porporato, 2015). As a result, only considering precipitation as input can yield extremely high water productivity, because only a part of the resource input is considered (Ali & Talukder, 2008). **Explicit organizational level and temporal scale**: A key component of defining system boundaries and internal compartments is to tie efficiency metrics to clearly defined organizational levels – at which distinct processes operate – and temporal scales, with transparent links across scales when multiple metrics are used. This ensures metrics are relevant to the scale considered and can be linked hierarchically across scales. In practice, efficiencies are often calculated at overlapping or mismatched scales – even within a single study – which obscures their interpretation and comparability. Agronomic studies of W tend to conflate short-term, organ-level measurements with ecosystem-scale efficiencies integrated over a year or more (Blum, 2005). Studies of soil C often consider both microbial growth and retention of C in the soil (He *et al*., 2026), but it is unclear how to reconcile the temporal scales for microbial growth (days to weeks) and the C stabilization process (months to years). There is little clarity on how efficiency metrics at different organizational levels and temporal scales relate to each other (Vadez *et al*., 2023; Congreves *et al*., 2021). Only a few approaches attempt to bridge efficiency across scales, and these typically rely on system-specific constructs (e.g. pools or residence times), limiting their use across different resources or ecosystems.

#### Matching inputs and outputs

Efficiency metrics should be defined as ratios between total outputs and total inputs of the same resource in the same units, for a given system. In this way, the metric is dimensionless and constrained between 0 and 1 at equilibrium, and it is independent of baseline inputs. Together, these properties ensure that comparisons across systems and resources are possible. Many efficiency definitions are not based on the total inputs and outputs that determine these efficiencies, for empirical reasons or focus on economic questions. Considering N as an example, anthropogenic N fertilization is considered as the only input, although also N deposition and biological N fixation play a role. Furthermore, efficiency should account for the total output, rather than a selected portion of the output. For example, when ecosystem-scale growth efficiency only considers plants (neglecting soils), or when extraction efficiency is limited to the marketable yield as output, although all fluxes should be considered. Such definitions may be appropriate for specific purposes, but can limit comparability and generalization when the excluded inputs or outputs differ among systems. In addition to missing inputs and outputs, often-employed definitions of efficiency deviate from the core concept of a ratio of outputs to input.

For example, treatment efficiencies quantify responses to incremental input additions around a reference treatment, rather than the full input–output relationship of the system (Raun & Johnson, 1999). As a result, treatment efficiencies are conditional on the baseline input level at which they are measured, making comparisons across systems, experiments, or management regimes problematic. Similarly, some efficiency metrics are based on static contents or stocks, which is fundamentally different from fluxes or storage changes – for instance, using leaf N content instead of the actual flux of N uptake (Poorter & Evans, 1998), or defining inputs as N available in the soil instead of the N input flux (Moll *et al*., 1982). A further complication arises when outputs are expressed in a different unit than the inputs, e.g. dry weight yield divided by W input, thus combining different resources, which means that resulting efficiencies values can take any value rather than being constrained between 0 and 1 under equilibrium, and are generally not comparable across systems and resources.

#### Defining three efficiency aspects

Efficiency metrics should be clearly linked to the processes they are meant to capture – biomass growth, extraction of resources from the system, or retention within the system – to avoid conflating distinct processes and to ensure meaningful comparisons across studies and systems. These correspond to three aspects of resource efficiency: growth, extraction, and retention. In the literature, RUE sometimes refers to growth efficiency, i.e. how much resource is converted into biomass, or an extraction efficiency, i.e. how much resource is taken out of the system, or a combination of both. Growth efficiencies are more tied to physiological processes, while extraction efficiencies inherently relate resource removed from the system, such as crop yield in an agricultural setting or trophic extraction by herbivores when focusing on plant-soil systems (Cebrian & Lartigue, 2004). However, the two are often used interchangeably (Blum, 2005), and the distinction between resource use and retention often remains implicit. Although retention is particularly important for the sequestration and storage of C, it is rarely framed explicitly as an efficiency metric (with some exceptions, Ernakovich *et al*. (2021); He *et al*. (2026)), while retention efficiency is rarely used for other resources such as N and W. Regardless of the specific aspect considered, efficiency metrics should be defined independently of the resource in question, with differences across resources emerging from the processes that generate input and output fluxes. For example, C efficiencies represent the efficiency of the use and retention of C as a building block of biomass and as an energy source. In contrast, N is not irreversibly lost through respiration as C is, so its dynamics are more about retaining N within living or non-living compartments. Finally, W efficiencies are more related to the fluxes through organisms. These differences in processes determine which aspects of efficiency – growth, extraction, or retention – are most informative for each resource.

## 3 General resource use and retention efficiency framework

We here present a framework for resource efficiencies that explicitly addresses the four conceptual needs identified above. First, we suggest consistent definitions that distinguish the three aspects of efficiency: growth, extraction, and retention. They are expressed in comparable formulations despite being tied to distinct processes. Second, we define efficiencies as ratios of output fluxes (or storage changes) to total input fluxes of the same resource in the same units, thereby keeping efficiency aligned with its core meaning as the fraction of matching inputs converted to outputs, providing easily comparable non-dimensional values. Third, we define the system boundaries including the partitioning of the system into core and auxiliary compartments, which clarifies where inputs enter, where outputs are measured, and how different fluxes contribute to each efficiency. Finally, we address implicit scale definitions by linking each efficiency aspect to specific temporal scales and organizational levels, thus providing a structured way to compare processes across scales, from rapid physiological responses to long-term ecosystem dynamics.

### 3.1 System compartments and fluxes

We define efficiencies of a generic resource *y* for explicitly defined system boundaries. These boundaries determine which fluxes are internal or external to the system, and thus define the system to be composed of the core compartment *u*, and two auxiliary compartments of extracted and retained *y*. The change in *u* over time (*G*) is governed by four fluxes (Fig. 1):

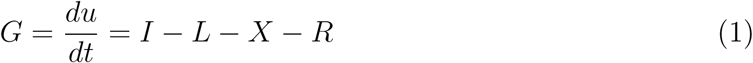

where *I* represents the inputs of *y* into the system, *L* are the losses of *y* to the external environment, where it is no longer part of the system or readily available. *X* is the extracted *y*, which is utilized outside of *u* and does not directly influence the internal fluxes of the system. R is the net flux of *y* into the retained pool, characterized by slow turnover.

**Figure 1:**
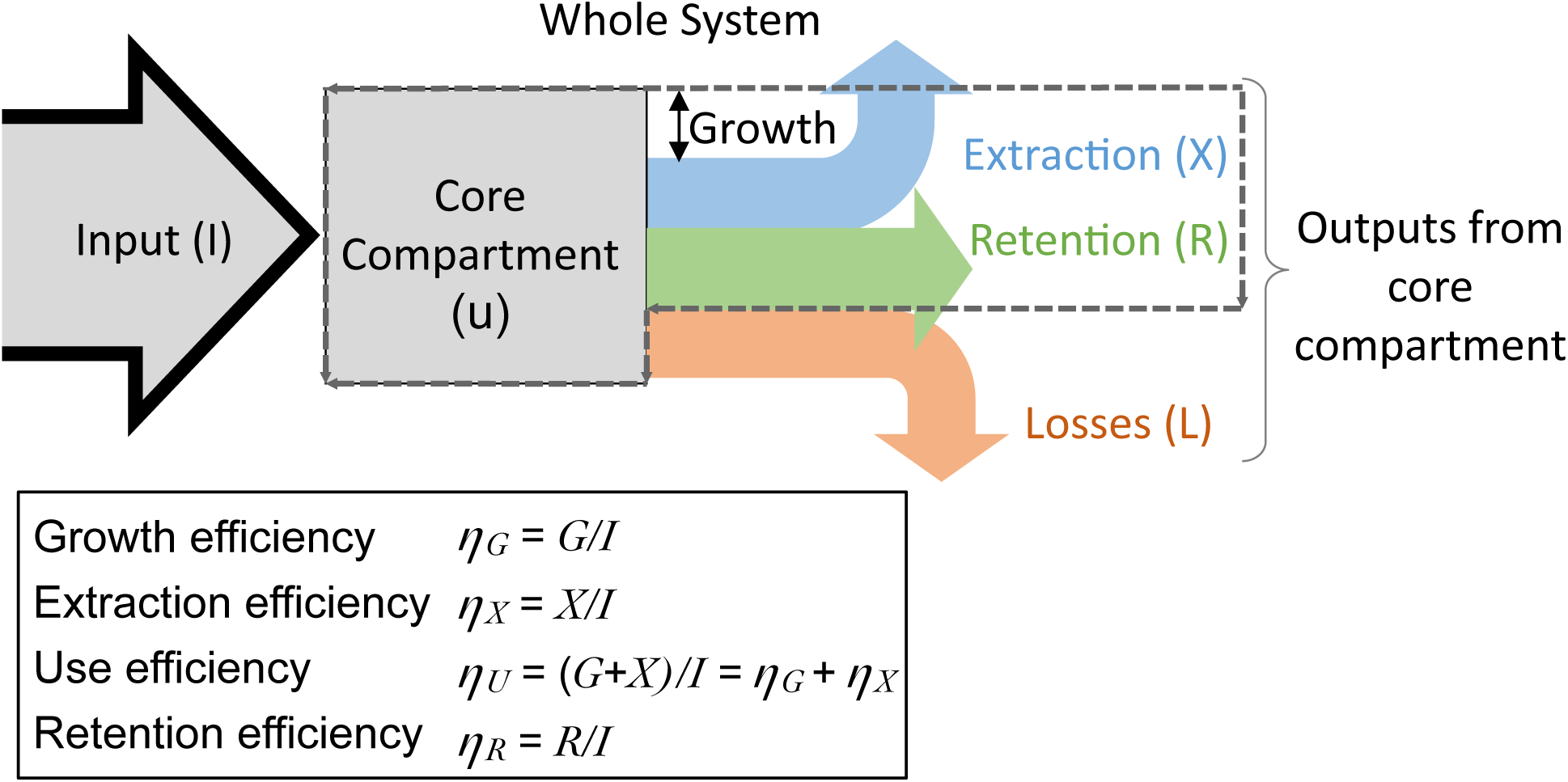
Fluxes in and out of the core compartment (arrows), within the system as a whole (dashed outline). Fluxes are: inputs (I), losses (L), extraction (X), retention (R), with the change in the core compartment *u* defined as *G* = 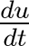. Accordingly, four efficiency metrics are defined as input-normalized outputs (e.g. *η_G_* is input-normalized growth, *G/I*.

The classification of a flux as input, loss, extraction, retention, or an internal transfer depends on the system boundaries: the same physical flux can be external to one system and internal to another, and can therefore contribute to different efficiency metrics depending on where the boundary is drawn. For an ecosystem, the inputs *I* can include both natural inputs, such as precipitation, and anthropogenic inputs, such as irrigation or fertilization, depending on the resource. *L* includes losses to the air, leaching into the subsoil, or other processes that transport resources beyond the system boundaries. The extraction *X* can include the resource *y* contained in harvested biomass in managed ecosystems, or in biomass consumed by higher trophic levels, such as herbivores, if the latter are defined to be outside system boundaries. The retained *y* is less bio-available compare with the other compartments, and typically no longer in living form.

### 3.2 Defining efficiencies

Based on eq. 1, we define four aspects of efficiency for resource *y*, each expressed directly as a ratio between output fluxes (or changes in storage) and input fluxes of that resource (Fig. 1). This formulation is generic across organizational levels; the relevant compartments and fluxes depend on the system boundary considered:

- resource growth efficiency, *η_G_* = *G/I* = 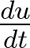 */I*, i.e. the change in compartment *y* divided by inputs;
- resource extraction efficiency: *η_X_* = *X/I*: extracted flux divided by inputs;
- resource use efficiency: *η_U_* = (X + 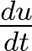)/*I* = *η_G_* + *η_X_*, i.e. the sum of growth in *u* and extracted flux from *u*, divided by inputs. This is the sum of the resource growth and extraction efficiencies;
- resource retention efficiency: *η_R_* = *R/I*, i.e. the flux to the sub-compartment that has slow turnover, divided by inputs.

Together, these definitions make the differences between growth, extraction, and retention explicit, directly linking each efficiency aspect to its underlying fluxes, thereby addressing the conceptual inconsistencies of current definitions. We note that for all these definitions, we will usually integrate both output and input (e.g. *X* and *I* for calculating *η_X_*) over a specific period of time, and only then divide output by input to arrive at the efficiency metric. This time period is often left implicit, but it is crucial that it is the same for output and input, and, as we discuss in the next subsection, is often associated with the aspect of efficiency, the organization level, and often with empirical realities of the measurement techniques.

To explore connections between the efficiencies of the same resource *y*, we divide eq. 1 by *I*:

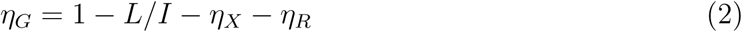

Rearranging eq. 2 and using the definition of *η_U_*:

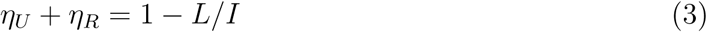

Since all biological systems have losses (i.e. *L >* 0), we arrive at the inequality:

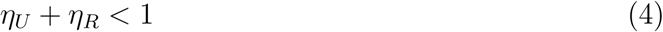

When the core compartment is at equilibrium, i.e. *du/dt* = 0, and assuming that fluxes *R* and *X* are always positive:

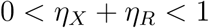

Both inequalities lead to an inherent trade-off between retention efficiency and use/extraction efficiency – to fulfill the inequality, their sum is constrained so increases in one efficiency is accompanied by decreases in the other.

### 3.3 Scales and their connection to different efficiencies

We can consider the above defined efficiencies at different time scales, from minutes to centuries, and organizational levels, from organ to ecosystem. However, the three efficiencies are most informative and most often used at specific organizational levels and temporal scales:

1. **Growth efficiency** is often measured at short timescales, e.g. minutes to days, when rapid physiological and biochemical processes inside organisms dominate. Growth efficiencies are therefore often considered at the **organ** or **organism** scale, where they are directly tied to physiological constraints. Typical examples include plant growth efficiency (biomass accumulation divided by gross photosynthesis) or microbial growth efficiency (biomass accumulation divided by resource uptake).
2. **Extraction efficiency** reflects both the dynamics of plant-soil-microbe interactions and broader ecosystem processes, such as the seasonal growth cycles of plants, litterfall, and root turnover. Due to these interactions, extraction efficiencies are typically considered at the **ecosystem level** and are measured at seasonal or yearly timescales. A typical example is crop nitrogen extraction efficiency (N in crop yield divided by N inputs). At these scales, growth efficiency can be less meaningful, as it would equal zero for organisms or communities with turnover time faster than annual (e.g. annual plants, most microorganisms).
3. **Retention efficiency** relates to long timescales, e.g. years to centuries, due to its focus on slow, cumulative processes involving biotic and abiotic processes, such as the buildup of soil organic matter and carbon stabilization. Due to the long timescales and the processes involved, it is typically considered at the ecosystem level, and up to the entire biosphere.

In common applications, growth, extraction, and retention efficiencies are often associated with progressively longer temporal scales and broader organizational levels. However, we can also evaluate efficiencies at a short timescale but broad organization level (e.g. sub-daily vegetation growth efficiency at whole plant community level), or a long timescale in individual organisms (e.g. annual tree growth and associated efficiency), as long as the relevant scale and system boundaries are explicitly defined.

## 4 Implementation and examples

In Table 1 we give several examples of the fluxes for different agricultural systems, and also include examples of an aquatic fishery and a non-managed terrestrial system to demonstrate that the framework can be applied beyond terrestrial-agricultural systems. We note that fluxes such as trophic transfer are classified as extraction when the receiving compartment lies outside the system boundary. In the following three subsections, we exemplify the framework, highlighting how it resolves the key requirements we previously noted. We begin with an agricultural ecosystem, showing how three characteristic timescales correspond to distinct definitions of N efficiency. We then compare C efficiencies using different system boundaries and organizational levels. Finally, we compare the efficiencies across ecosystems for different resources, illustrating the consistency of the framework across resources and environmental contexts.

**Table 1:** Examples of inputs (I), losses (L), extraction (X), and retention (R) fluxes, defined relative to core compartment, across ecological systems (Fig. 1). In each example, the system and core compartment together define the relevant system boundary relevant for the efficiency calculation.

| System (resource) | Core com-partment | Inputs (I) | Losses (L) | Extracted (X) | Retained (R) |
|---|---|---|---|---|---|
| Annual crop system (N) | vegetation + soil inor-ganic N | fertilization; deposition; fixation | leaching; denitrification | harvested yield | Δ soil or-ganic N |
| Annual crop system (C) | vegetation + labile-C soil | photosynthesis | respiration | harvested yield | Δ immo-bile soil organic C |
| Plants (C) | leaves | photosynthesis | respiration; herbivory | photosynthetes flow | dead leaves |
| Microbial community (C) | assimilated intermedi-ates | organic C up-take | respiration; detritivory | biomass growth | Δ necro-mass |
| Grassland ecosystem (N) | vegetation + soil inor-ganic N | fertilization; deposition; fixation | leaching; denitrification | mowing | Δ soil or-ganic N |
| Grassland ecosystem (W) | vegetation + acces-sible soil moisture | precipitation | evaporation; runoff | mowing | Δ soil moisture storage |
| Fishery (C) | food web | photosynthesis | respiration | fishing | Δ sedi-ment pools |
| Savanna (N) | vegetation + soil | deposition; ex-cretion | leaching; deni-trification | mobile herbi-vore consump-tion | Δ soil or-ganic N |

### 4.1 Role of temporal scale of efficiencies

To illustrate how timescales shape efficiency metrics, we consider a stylized agricultural ecosystem with annual cropping and the associated fluxes of N (first row of Table 1). The qualitative changes of the system compartments, based on empirical patterns (Bender *et al*., 2013; Kätterer *et al*., 2011), are illustrated in Fig. 2. The first step to define resource efficiencies is to set the system boundaries and define its core compartment. Here the system boundaries encompass surface soil and plants, so that N leached below the rooting zone or emitted as N gas is effectively lost from the system. The core compartment *u* is conceptualized as the sum of plant biomass and soil inorganic N (cyan curve in Fig. 2b). While defining *u* in this way might not seem intuitive, it is essential for consistency when assessing growth on the ecosystem scale, because resource inputs enter the system through the soil rather than directly into plant biomass.

**Figure 2:**
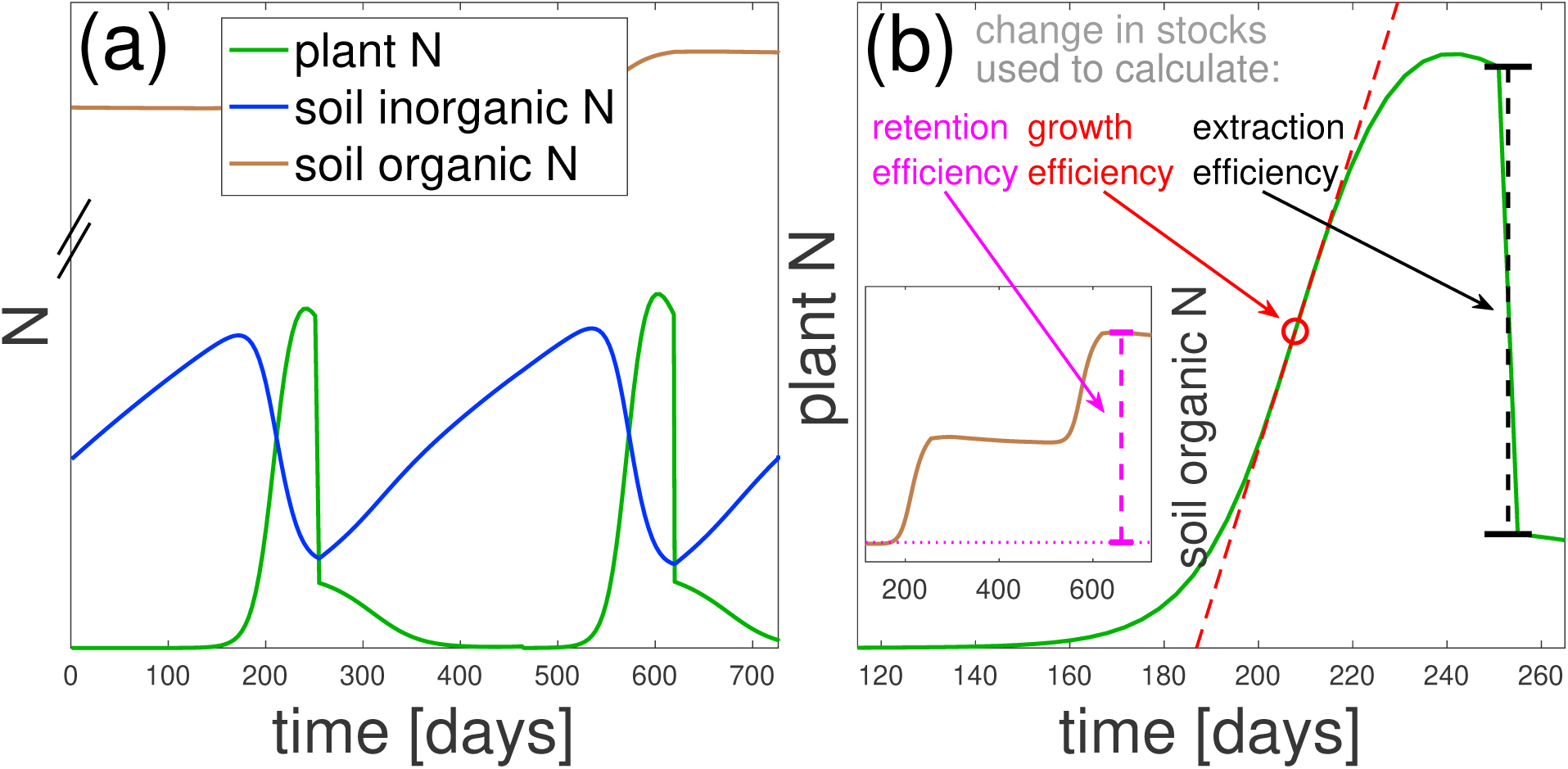
Growth, extraction and retention efficiencies, for an agroecosystem consisting of a fertilized annual crop grown over two years. **(a)** Dynamics of plant (in green) and soil nitrogen (N) stocks, separating inorganic (in blue) and organic (in brown) N. **(b)** Calculations of three efficiencies based on ecosystem dynamics, where compartment *u* (including both plant N and soil inorganic N) is plotted in cyan. Growth efficiency is calculated as the slope of change of the *u* stock (red) relative to the N daily inputs to the system. Extraction efficiency is calculated as the harvested biomass (pre- to post-harvest difference; black), relative to the annual inputs. Retention efficiency is calculated as the change in soil organic N over two years (magenta), relative to the N inputs into the system over the same time.

Over a year (Fig. 2a), plant biomass (green) increases rapidly after planting, with growth slowing as the crop approaches maturity, followed by an abrupt decline at harvest (Bender *et al*., 2013), leaving below-ground biomass to decay later on. Plant-available soil inorganic N (blue) receives continuous inputs, primarily through dissolution of fertilizer (assumed here to release slowly for simplicity) and organic matter mineralization, and is slowly lost to the environment. This inorganic N accumulates during periods of low plant uptake, and declines during the growing season as it is taken up by plants, with a small fraction contributing to the longer-term soil organic N pools. Harvested biomass constitutes an extracted flux from the system, whereas unharvested plant residues are retained and slowly transferred to soil organic N (brown). Repeated inputs of plant residues and immobilization year after year can lead to a gradual accumulation of soil organic N (brown), reflecting long-term changes of soil organic matter (Kätterer *et al*., 2011).

The N growth efficiency *η_G_* is estimated here over a short period of time, e.g. one day (red circle Fig. 2b), as the ratio between the N stock change in the *u* compartment over that day, and the daily N input into the soil inorganic N compartment. This timescale is consistent with empirical estimates of *η_G_*, although such estimates are more commonly made for other resources (e.g. C or W) and often at smaller organizational levels (e.g. individual plants).

The N extraction efficiency *η_X_* is the ratio of the annual yield (i.e. how much biomass in units of N are harvested), divided by the total N inputs throughout the year (black dashed line Fig. 2b), corresponding to the common agronomic definition of N use efficiency at the field level (Cassman *et al*., 2002). In agronomic studies, however, outputs are often measured as dry biomass and inputs are often limited to fertilization alone. Although the measurement of biomass change is done at a single time point (vertical black line Fig. 2b), this biomass is the cumulative growth over the growing season, and thus related to a time scale of a year.

The N retention efficiency *η_R_* is based on change in the soil organic N compartment over the period of two years (magenta dashed line Fig. 2b, inset). This change is divided by the inputs over the same two-year period, giving us the retention efficiency *η_R_*. We note that although we show here a measurement over a period of two years for illustration purposes, changes in soil organic N typically need to be estimated over much longer times to be distinguishable from background variability, e.g. over a decade or more (Kätterer *et al*., 2011).

We note two points about the described efficiency definitions (Fig. 2b). First, to ensure all three efficiencies are comparable, the same N input into the soil and the same *u* compartment (plant N + soil inorganic N) need to be used for the calculations. In practice, most studies using growth efficiency track inputs directly into the plants, i.e. plant N uptake (Berendse & Aerts, 1987), but if we want to consider the ecosystem scale then our core compartment needs include soil inorganic N. Second, we can calculate efficiencies for other resources in a similar manner, with comparable correspondence between the aspect of efficiency and timescale. The main difference will be the input sources, e.g. from rain and irrigation for *W* and from photosynthesis and soil amendments for *C*.

### 4.2 Role of system boundaries in carbon dynamics

We exemplify C fluxes and related efficiencies in an ecosystem and at smaller organizational level, such as a microbial community or a plant canopy (rows 2-4 of Table 1). We aim to shed light on the relationship between different efficiencies for the same resource, when they are assessed at the same (e.g. an ecosystem) or at different levels of organization (e.g. an ecosystem vs. a compartment within it).

We first compare retention and extraction efficiencies (*η_R_* and *η_X_*), defined using the same boundaries (an agricultural ecosystem) using data from two long-term maize field studies (Fig. 3a, (Zhang *et al*., 2015, 2022)). The system includes plants, soil, and microbes, with the core compartment comprising plants and labile soil C (including the microbial community). Extraction consists of harvested plant biomass in units of C mass; retention refers to soil C sequestration; C losses occur from autotrophic and heterotrophic respiration, or leaching. The retention and extraction efficiencies are coupled because they are calculated with the same system boundaries and the same C input from primary production, so that their sum cannot exceed 1 (Fig. 3a, dashed black line). In practice, the data points are far from this line due to, e.g. biophysical limits of photosynthesis and autotrophic and heterotrophic respiration. Because of these inherent C losses, we can speculate about a frontier above which efficiencies are not biologically or physically possible (dotted red line). In general, regardless of whether the black or red lines are the hard-limit, there is an unavoidable trade-off between extraction and retention efficiencies at the ecosystem level, and exploring this trade-off could shed light on how much efficiencies can be improved in a given ecosystem.

**Figure 3:**
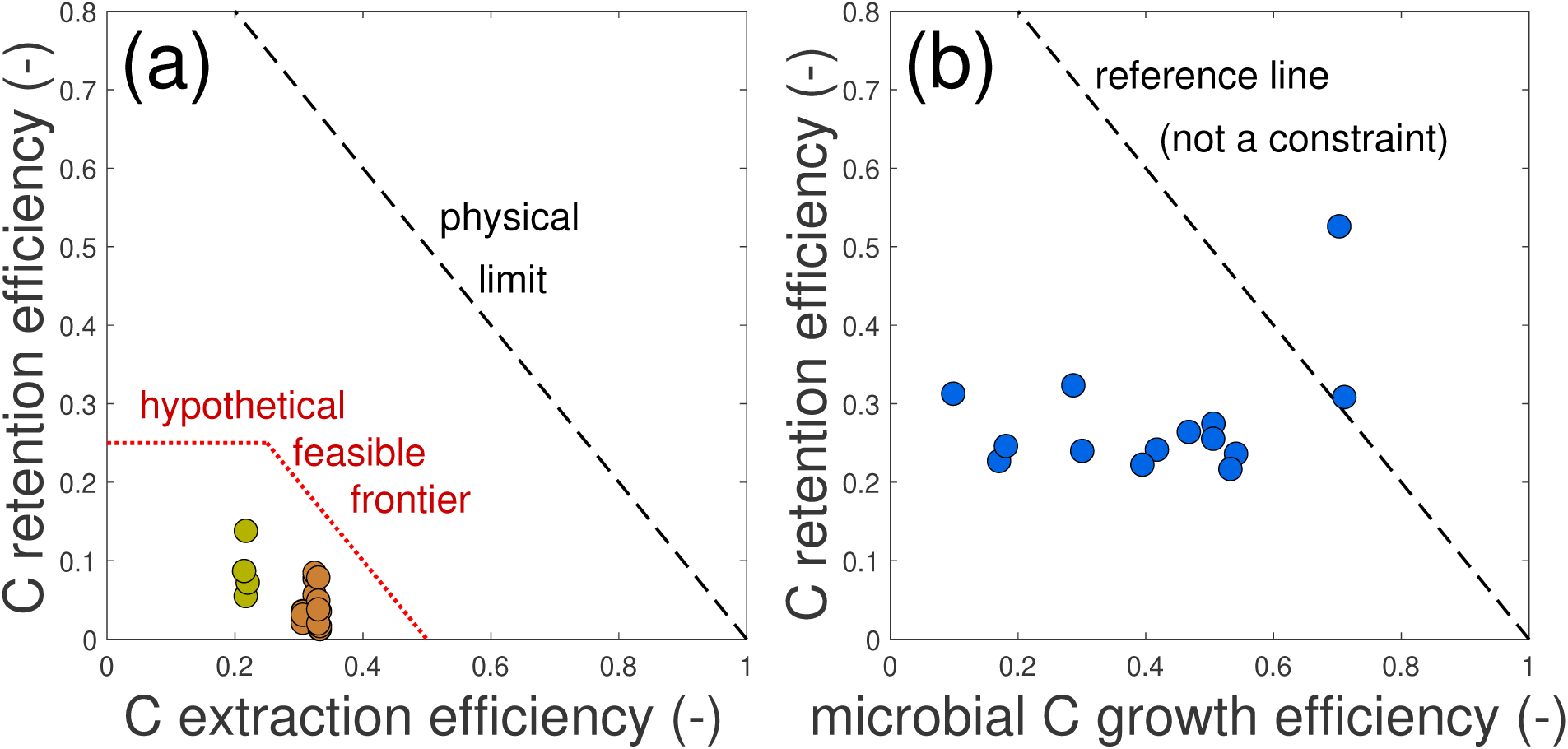
Comparison of C efficiencies within different system boundaries, based on data from the literature. **(a)** Comparison of C extraction efficiency and C retention efficiency at the ecosystem level, for a harvested maize crop-field. An inherent connection between the two efficiencies, leads to a physical limit (black dashed line): their sum cannot be higher than 1. A feasible efficiency frontier (red dotted line) is calculated by assuming a plant C growth efficiency of 0.5 (Manzoni *et al*. (2018); Fig.7c) as an upper bound for extraction efficiency (diagonal red line) and a maximal C retention efficiency (horizontal red line) of 0.25 (Manzoni *et al*. (2018); Fig.7b). **(b)** Comparison of C retention efficiency and C growth efficiency for artificial soils supplemented with C. When normalizing soil C accumulation by C inputs (i.e. calculating *η_R_*), no simple relation between the growth and retention efficiencies emerges. Data sources: (a) Zhang *et al*. (2015) and Zhang *et al*. (2022) in yellow and orange, respectively; (b) Kallenbach *et al*. (2016). C inputs for Zhang *et al*. (2015) are calculated as plant biomass multiplied by a gross-growth efficiency of 0.4 (Manzoni *et al*., 2018).

Next, we compare an ecosystem efficiency with a compartment efficiency, specifically ecosystem C retention efficiency *η_R_* with microbial C growth efficiency *η_G_* (Fig. 3b). Here, the system boundaries differ: the larger system encompasses the soil–plant ecosystem, while the other is restricted to the microbial community, with the core compartment defined by assimilated intermediates. We compare ecosystem-scale C retention efficiency with compartment-level microbial C growth efficiency, using a laboratory experiment with artificial and initially C-free soils supplied with C inputs (Kallenbach *et al*., 2016). The original data indicate a clear positive correlation between microbial C growth efficiency and soil organic C accumulation, suggesting that microbial necromass resulting from efficient conversion of C inputs into new microbial biomass is the source of soil organic C (Kallenbach *et al*., 2016). However, when normalizing C accumulation by C inputs to the ecosystem, i.e. calculating the C retention efficiency of the ecosystem, this positive relation disappears and the obtained retention efficiency is essentially constant across microbial growth efficiencies (Fig. 3b). This result illustrates that an efficiency at one organizational level can contribute to, but does not necessarily determine, the efficiency at another level. By using our definition of retention efficiency, we can remove the effect of C inputs on retention amounts, allowing us to focus on the inherent efficiency of the system.

In general, linking these two efficiencies requires a hierarchical approach, in which microbial C growth efficiency, together with other soil properties, is used to quantify C retention. Eq. 2 offers a simple mathematical relation to explore this approach. Importantly, we should not expect a direct relationship of the type illustrated in Fig. 3a, because there is no physical limit constraining the combinations of microbial-growth and ecosystem-retention efficiencies (dashed line). The lack of a limit can be understood as follows: organisms that are highly efficient (high *η_G_* in eq. 2) allocate a greater fraction of their C inputs to growth, but this does not necessarily imply lower ecosystem-level retention because other fluxes also contribute to the ecosystem C balance. At the ecosystem level, C losses might also be reduced (low *L/I* in eq. 2), causing *η_R_* to be independent of *η_G_*. Indeed, two data points in the example of Fig. 3b lie to the right of the diagonal, reflecting the absence of a trade-off between the two efficiencies. This illustrates that efficiencies calculated at different organizational levels need not exhibit the same trade-offs, even when they describe the same resource.

### 4.3 Efficiencies across ecosystems

The framework we propose allows resource efficiencies to be defined consistently at a given scale, as ratios between inputs and outputs of the same resource. This consistency makes it possible to compare efficiencies across ecosystems and environmental gradients, even when multiple drivers (e.g. fertilization, precipitation) covary. To illustrate this, we compare efficiencies of N and W in managed grasslands (bottom two rows of Table 1). The system is defined as the grassland ecosystem, comprising vegetation and soil; the core compartment consists of live vegetation together with the labile, plant-accessible pools of N or W, which differ between resources. We re-analyze data from a long-term grassland experiment conducted at four sites in Japan spanning a strong north–south gradient in temperature, precipitation, and N inputs (Hirata *et al*., 2013). At each site, two fertilization treatments were applied: a conventional inorganic N treatment and an organic treatment with reduced inorganic N but substantial manure inputs. Because wetter sites also receive higher N inputs and exhibit higher productivity, N and W availability are strongly confounded across the gradient.

Figure 4 illustrates how extraction efficiencies *η_X_* defined within our framework reveal patterns of resource efficiency. For N extraction efficiency, a clear pattern emerges along the N-input gradient (Fig. 4a): N extraction efficiency declines systematically with increasing fertilization, while showing no clear trend with precipitation (Fig. 4b), despite the strong covariance between rainfall and N inputs across sites. This indicates that N extraction efficiency can isolate responses to N availability itself, even under confounding environmental gradients. Moreover, N extraction efficiency values exceed 1 at several sites, indicating that N export exceeds inputs and thus partly supported by internal ecosystem N pools (N mining). Thus, because the efficiency is defined relative to external inputs over the specified period and system boundary, values above 1 are interpretable as net export beyond contemporaneous external inputs.

**Figure 4:**
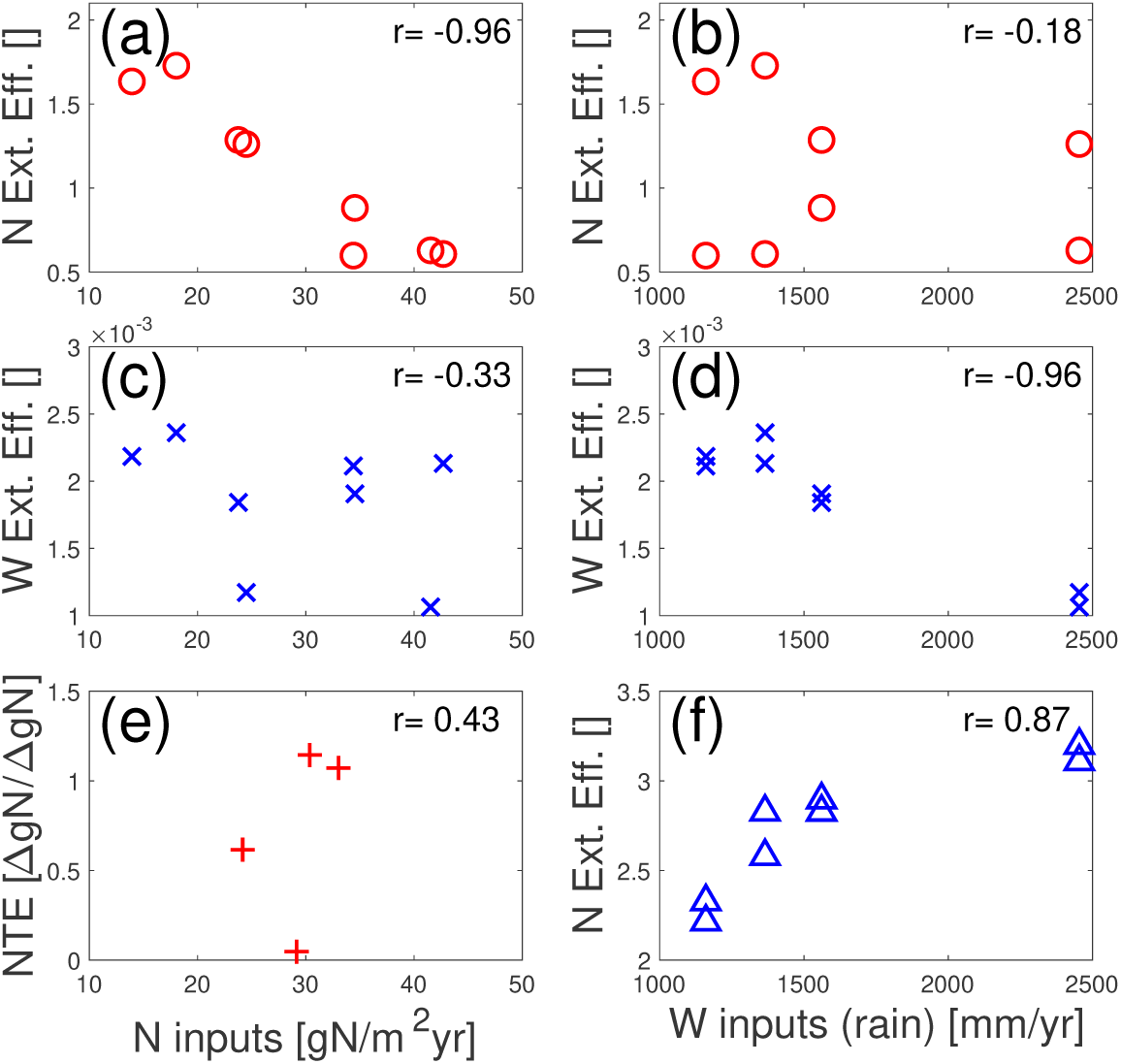
Ecosystem-scale N and W efficiencies across a fertilization and climatic gradient in Japanese grasslands (Hirata *et al*., 2013). Data spans four sites along a north–south gradient, with both N inputs and precipitation increasing toward the south. Each site has an inorganic N treatment and an organic treatment with reduced mineral N but substantial manure inputs. Panels are organized by resource (rows) and by input gradient (columns): responses to N inputs are shown on the left, and responses to precipitation on the right. **(a,b)**: N extraction efficiency; **(c,d)**: W extraction efficiency; **(e,f)**: commonly used ecosystem-scale metrics for comparison – N treatment efficiency (e) and water-use efficiency (f). N treatment efficiency is defined as the yield response (expressed in units of N) relative to the difference in mineral N inputs between treatments, while W extraction efficiency is defined as gross primary productivity per unit evapotranspiration. Extraction efficiencies relate total ecosystem outputs to total inputs of the same resource. For N inputs, atmospheric deposition and biological fixation are assumed constant at 4 [gN/m^2^yr] across sites (Keuter *et al*., 2014); evapotranspiration is derived from the GLEAM dataset (Miralles *et al*., 2011). Yield N content is calculated as 2 + 0.05*I* [%], where *I* is the non-manure N input flux [gN/m^2^yr], C content as 45%, and W content is calculated by assuming a fresh-to-dry mass ratio of 4.

A parallel result is obtained for W extraction efficiency, which declines with increasing precipitation (Fig. 4d), consistent with diminishing marginal returns of additional W inputs under wetter conditions, while showing little systematic variation along the N-input gradient (Fig. 4c). The absolute values of extraction efficiencies of N and W differ substantially, reflecting differences in how N and water are processed and retained in ecosystems, rather than differences in units or scaling. More generally, these results illustrate how extraction efficiencies can reveal interpretable, resource-specific patterns, even when productivity increases along multiple, confounded gradients.

To better highlight the usefulness of this framework, the bottom row compares these results with two commonly used efficiency metrics. N treatment efficiency (Fig. 4e) shows no clear pattern along either gradient, reflecting its focus on responses to specific experimental contrasts rather than whole-system resource use. Similarly, W extraction efficiency increases with precipitation (Fig. 4f), yielding a positive relationship that arises because productivity increases strongly along the rainfall gradient, due to concomitant increases in N inputs, while evapotranspiration increases more weakly. As a result, W extraction efficiency primarily reflects variation in ecosystem productivity rather than the efficiency with which W inputs are converted into exported biomass.

Overall, this analysis illustrates how defining efficiencies consistently as ecosystem-scale, total input–output ratios provides a transparent and interpretable framework for comparing resource use across ecosystems. By separating efficiency from productivity and by remaining robust to confounding environmental gradients, this approach complements existing metrics and offers a useful tool for cross-system comparisons of how different resources are acquired, processed, and exported.

## 5 Discussion

The framework developed here resolves four recurring sources of confusion in the resource efficiency literature by: i) providing a process-based organization that distinguishes growth, extraction, and retention efficiency, ii) matching units expressing all efficiencies as ratios of inputs and outputs of the same resource, iii) defining explicit system boundaries through defined core and auxiliary compartments, and iv) explicit treatment of temporal and organizational context. Together, these features make efficiencies transparent, dimensionless, and comparable across systems, scales, and resources. We emphasize that combining different resources and units in the calculations is not inherently wrong, and can help answering some research questions. However, such estimates should not be called efficiencies. By definition, an efficiency is the ratio of useful output to total input of the same resource, measuring how much of what goes in comes back out in usable form. We recommend to always clearly define system boundaries and organizational and temporal scales.

Many existing definitions of resource use efficiency map onto our definitions of growth efficiency, extraction efficiency, and retention efficiency (Fig. 2). Each of these captures a different aspect of the resource use and fate. Growth efficiency quantifies the conversion of acquired resources into biomass; extraction efficiency measures the proportion of resource taken from the environment; and retention efficiency reflects how much of the resource remains stored in the system over time. While these efficiencies can in principle be calculated at any organizational level and temporal scale, they capture different processes and are therefore most informative and interpretable at different scales: growth efficiency aligns with internal processes and the flux measurements used to quantify them, and is therefore most meaningful at short time scales and lower organizational levels; extraction efficiency is usually defined at the ecosystem level and over time scales long enough for resources to be removed; and retention efficiency requires sufficiently long time scales for storage to be meaningfully assessed. Depending on the resource and system, this can extend from years to decades or longer, as illustrated by studies of nutrient retention in soils and catchments (Stoddard, 1994).

The notion of RRE is used less often than the other efficiencies, and mostly for quantifying the retention of C in soils and sediments (Stewart *et al*., 2007; Alin & Johnson, 2007), in relation to climate change mitigation. Using RRE also for nutrients could be useful to compare approaches for eutrophication control. Because ecosystem management often aims to maximize both biomass production and resource retention, comparing retention efficiency with growth and extraction efficiencies provides a way to explore their trade-offs, as illustrated for extraction efficiency in Fig. 3. By focusing on input and output fluxes (rather than stocks), RRE allows for a direct comparison between ecosystems that differ greatly in their retention stocks, such as forests and crop fields.

When efficiencies are calculated using the same system boundaries, trade-offs among efficiencies become meaningful and easy to interpret (Fig. 3a). When boundaries used to compute different efficiency metrics do not match, interpretations require caution (Fig. 3b). Metrics computed with non-matching boundaries are not trivially related, and should not be expected to map onto one another in simple ways. Furthermore, temporal mismatches complicate interpretation, as efficiencies might reflect processes operating at different distances from equilibrium – for example, growth efficiency is often used to quantify rapid changes while retention efficiency is employed at multi-annual scales where changes in labile pools average out. Mismatched boundaries thus not only affect individual metrics, but also obscure relationships among efficiencies – process-level values do not necessarily predict ecosystem-level outcomes, and combining data across levels and scales can obscure genuine trade-offs. Clearly defining the organizational level, temporal scale, and system boundaries is therefore required for meaningful comparison.

Mixing units when defining ‘efficiencies’ can be appropriate depending on the research question, but such quantities should not be interpreted as efficiencies in the sense used here. For instance, metrics commonly labeled as ‘W use efficiency’ and calculated as biomass yield per unit W input, consider the fluxes of different resources interacting within the system, rather than tracking a single resource through the system. As such, they are better understood as measures of (resource) productivity. More broadly, several commonly used metrics fall outside our definition of efficiency while remaining informative and useful. These include treatment efficiency – which quantifies change relative to added inputs, rather than total input-output throughput (Fig. 4e *vs.* – Fig. 4a), and metrics derived from stocks rather than fluxes, such as leaf N content rather than N uptake over time. What these cases share is that the quantity being measured does not track a single resource from input to output. Recognizing this distinction does not diminish their utility, but clarifies what they measure and prevents conflation with single-resource efficiencies such as RUE and RRE.

Efficiencies as defined here can be useful to compare systems (Manzoni *et al*., 2018). However, similarly to other common formulations of resource efficiency, the proposed framework masks the internal processes that determine this efficiency, effectively treating complex biological, biogeochemical, or ecological processes as a black box. In other words, efficiencies *per se* do not always carry sufficient process information for clear relations to emerge – either between efficiencies, or between an efficiency and a flux or stock of interest. Therefore, efficiencies should be interpreted with caution when used as proxies for ecosystem functions. In the example of soil organic C accumulation, microbial C growth efficiency can predict soil organic C stocks (Tao *et al*., 2023; Kallenbach *et al*., 2016), but C growth efficiency is not related to the C retention efficiency (Figure 3b). Microbial growth and necromass formation provide C for organic C stabilization and are thus expected to have stronger predictive power for SOC (He *et al*., 2026). More generally, the ecological meaning of an efficiency depends on the resource requirements and stoichiometric constraints of the organisms involved, because the use of one resource is often coupled to the availability of others.

To gain deeper insight, we need to “open” the complex biological, biogeochemical, and ecological processes and examine how efficiencies arise from interactions at multiple organizational levels: from ecosystem to species communities and organisms, and down to organs, and cells. Applying our framework iteratively across these levels offers a structured way to decompose efficiencies into their underlying components. This hierarchical interpretation preserves the simplicity and comparability of the aggregate ratio while linking it to mechanistic processes, thereby improving both interpretation and explanatory power.

We have proposed a conceptual framework for comparing resource efficiencies across systems that have historically been described in incompatible terms, from leaf-level physiology to catchment hydrology, from croplands to forests, from carbon to water to nitrogen. The framework is not tied to a particular system type, but instead identifies the relevant compartments, fluxes, and system boundaries for each application. Rather than replacing existing metrics, the framework clarifies what each metric measures and under which conditions comparisons are valid. The most immediate practical implication is the explicit treatment of RRE, which opens a direct and dimensionally consistent basis for comparing biomass production against long-term resource storage – a trade-off central to both ecosystem management and Earth system modeling. Further, the proposed definition of efficiencies facilitates comparisons across systems and resources.

## 6 Acknowledgments

We thank Yair Mau for helpful comments on the manuscript. The Swedish research council funded this research (2023-04870).

## Appendix: Review of efficiency definitions and use

To explore the literature on the relationship between efficiency and key resources (nitrogen, carbon, water), a systematic review was conducted using Web of Science in December 2024. Searches were performed for each resource together with the term efficiency (e.g. water AND efficiency), without restricting results to exact phrases. For each search, the 100 most-cited articles were screened (200 for carbon, as fewer relevant articles were identified in the initial screening), and only those articles directly relevant to the topic were retained for analysis. Relevance was determined by focusing on cases where “efficiency” referred to ecological or biological contexts (rather than, e.g. chemical synthesis), and that the efficiency was related to the resource in question. This screening yielded 80, 32, and 52 relevant articles for nitrogen, carbon, and water, respectively. Each study was categorized into one of three research fields (agriculture, biology, ecology). Efficiency definitions were analyzed in depth for the 30 most-cited relevant articles per resource, and the type of definition of efficiency was noted (one definition or more). The percentages of studies, by research field and the efficiency definition of this review are summarized in Table S1. The full list of 30 most cited articles per resource, with notes on field of study and efficiency definitions used, are given in Table S2.

**Table S1:** Summary of studies reviewed for N, C, and W in relation to their fields of study and efficiency definitions.

| **Category** | **N (Nitrogen)** | **C (Carbon)** | **W (Water)** |
|---|---|---|---|
| **Field of Study** |  |  |  |
| Agriculture | 79% | 6% | 46% |
| Biology | 9% | 6% | 15% |
| Ecology | 12% | 88% | 39% |
| **Efficiency Definitions** |  |  |  |
| Organ-Scale: production/losses | 0 | 0 | 60% |
| Organism-Scale: growth/uptake | 0 | 67% | 47% |
| Organism-Scale: growth/content | 20% | 0 | 0 |
| Ecosystem Scale: growth/all-inputs | 40% | 13% | 20% |
| Ecosystem Scale: growth/added-inputs | 40% | 0 | 0 |
| Ecosystem Scale: retention & export | 0 | 20% | 0 |
| Only yield/grain | 67% | 0 | 27% |
| Production with vs. without inputs | 23% | 0 | 0 |
| True dimensionless | 33% | 90% | 0 |

**Table S2:**
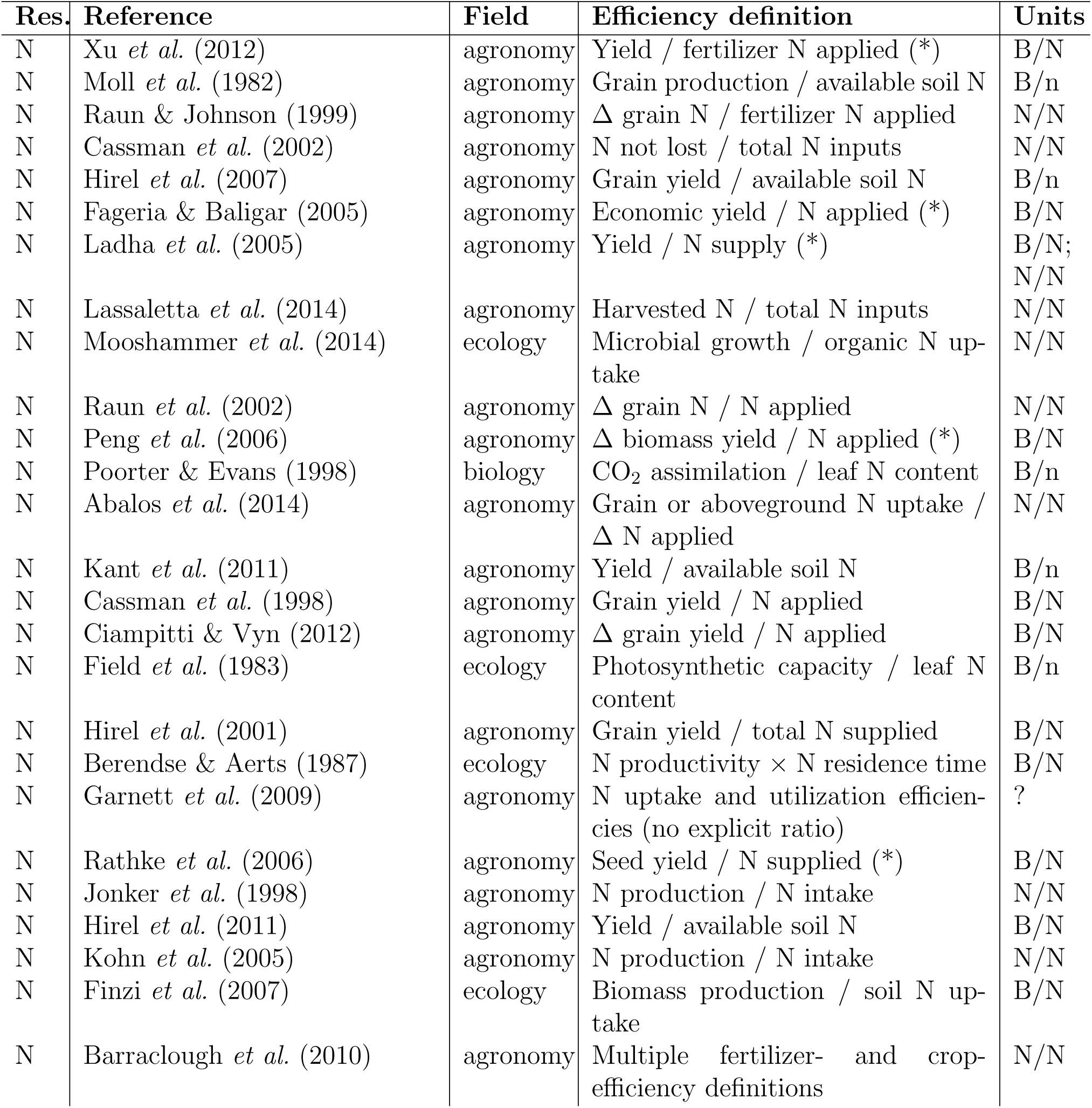
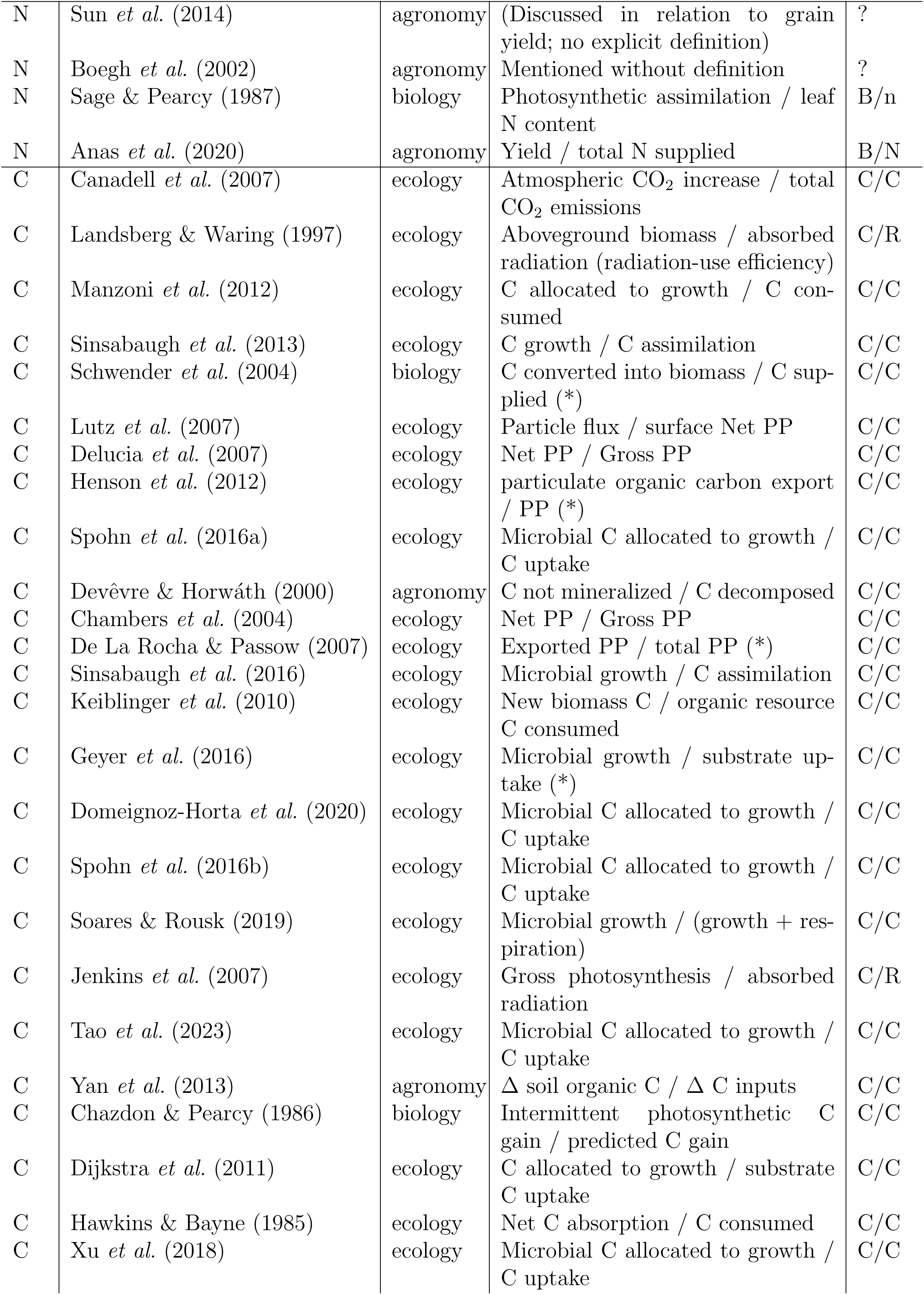
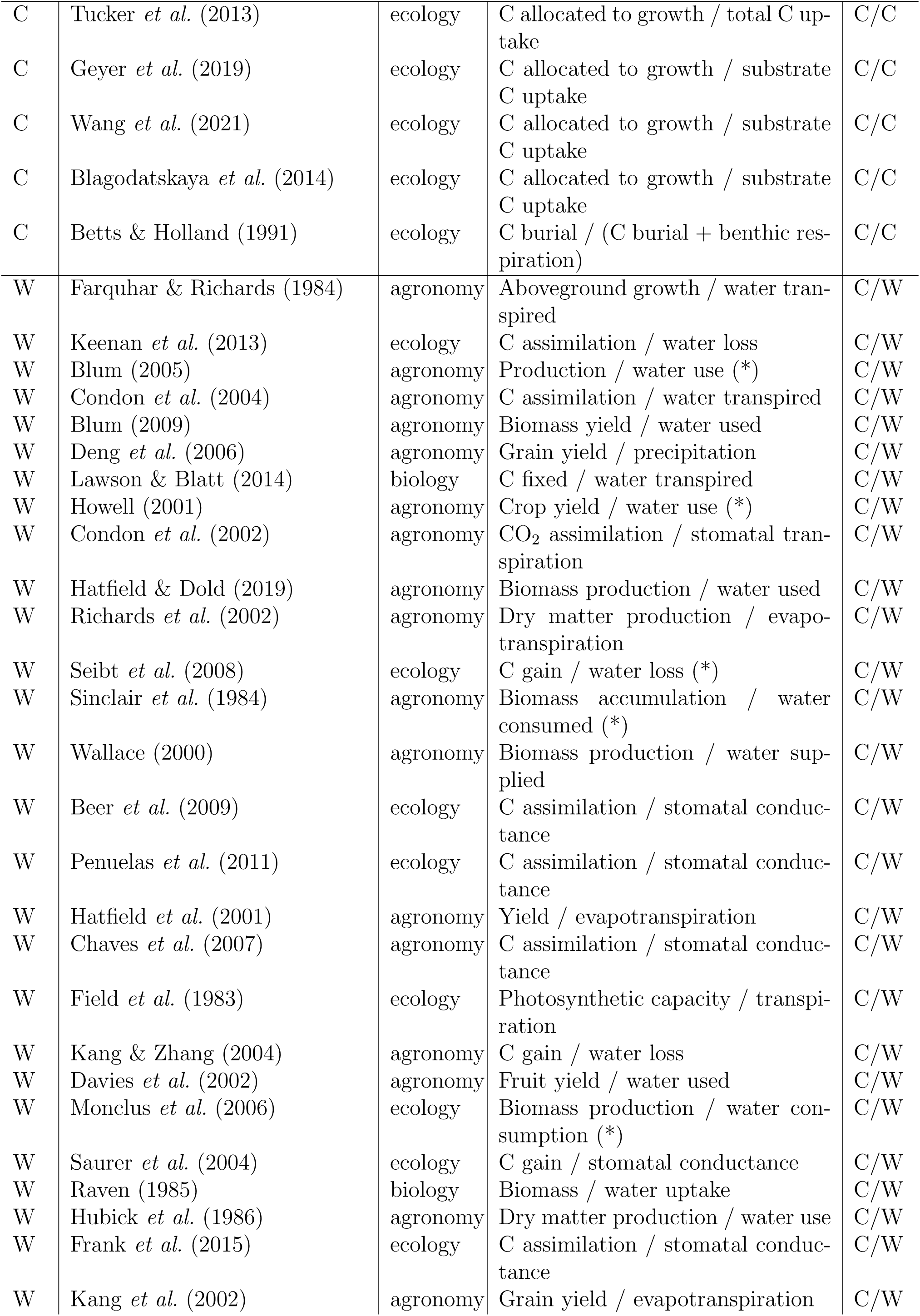
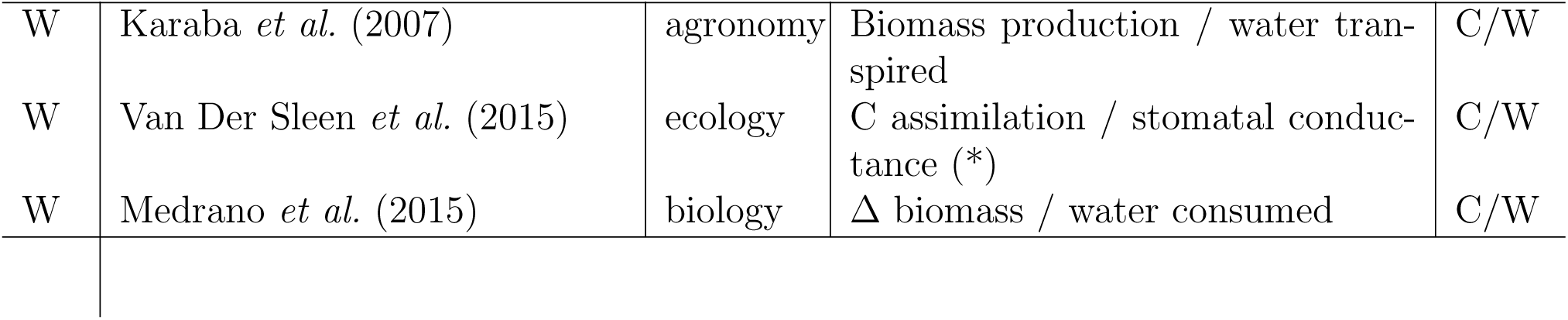
Efficiency definitions and corresponding units reported in the selected studies on nitrogen, carbon, and water use efficiency. Definitions are presented in abbreviated form to facilitate comparison across studies. When multiple definitions were discussed in a paper, only the first or principal definition is reported, with (*) indicating that additional formulations were considered. The notation Δ indicates a difference between treatments or conditions (e.g., fertilized and unfertilized plots). Abbreviations for fluxes: N, nitrogen; C, carbon; W, Water; B, biomass; R, radiation. Other Abbreviations: nitrogen as stock (i.e. not flux); PP, primary production.

| **Res.** | **Reference** | **Field** | **Efficiency definition** | **Units** |
|---|---|---|---|---|
| N | Xu *et al.* (2012) | agronomy | Yield / fertilizer N applied (*) | B/N |
| N | Moll *et al.* (1982) | agronomy | Grain production / available soil N | B/n |
| N | Raun & Johnson (1999) | agronomy | Δ grain N / fertilizer N applied | N/N |
| N | Cassman *et al.* (2002) | agronomy | N not lost / total N inputs | N/N |
| N | Hirel *et al.* (2007) | agronomy | Grain yield / available soil N | B/n |
| N | Fageria & Baligar (2005) | agronomy | Economic yield / N applied (*) | B/N |
| N | Ladha *et al.* (2005) | agronomy | Yield / N supply (*) | B/N; N/N |
| N | Lassaletta *et al.* (2014) | agronomy | Harvested N / total N inputs | N/N |
| N | Mooshammer *et al.* (2014) | ecology | Microbial growth / organic N up-take | N/N |
| N | Raun *et al.* (2002) | agronomy | Δ grain N / N applied | N/N |
| N | Peng *et al.* (2006) | agronomy | Δ biomass yield / N applied (*) | B/N |
| N | Poorter & Evans (1998) | biology | CO<sub>2</sub> assimilation / leaf N content | B/n |
| N | Abalos *et al.* (2014) | agronomy | Grain or aboveground N uptake / Δ N applied | N/N |
| N | Kant *et al.* (2011) | agronomy | Yield / available soil N | B/n |
| N | Cassman *et al.* (1998) | agronomy | Grain yield / N applied | B/N |
| N | Ciampitti & Vyn (2012) | agronomy | Δ grain yield / N applied | B/N |
| N | Field *et al.* (1983) | ecology | Photosynthetic capacity / leaf N content | B/n |
| N | Hirel *et al.* (2001) | agronomy | Grain yield / total N supplied | B/N |
| N | Berendse & Aerts (1987) | ecology | N productivity × N residence time | B/N |
| N | Garnett *et al.* (2009) | agronomy | N uptake and utilization efficien-cies (no explicit ratio) | ? |
| N | Rathke *et al.* (2006) | agronomy | Seed yield / N supplied (*) | B/N |
| N | Jonker *et al.* (1998) | agronomy | N production / N intake | N/N |
| N | Hirel *et al.* (2011) | agronomy | Yield / available soil N | B/N |
| N | Kohn *et al.* (2005) | agronomy | N production / N intake | N/N |
| N | Finzi *et al.* (2007) | ecology | Biomass production / soil N up-take | B/N |
| N | Barraclough *et al.* (2010) | agronomy | Multiple fertilizer- and crop-efficiency definitions | N/N |
| N | Sun *et al.* (2014) | agronomy | (Discussed in relation to grain yield; no explicit definition) | ? |
| N | Boegh *et al.* (2002) | agronomy | Mentioned without definition | ? |
| N | Sage & Pearcy (1987) | biology | Photosynthetic assimilation / leaf N content | B/n |
| N | Anas *et al.* (2020) | agronomy | Yield / total N supplied | B/N |
| C | Canadell *et al.* (2007) | ecology | Atmospheric CO<sub>2</sub> increase / total CO<sub>2</sub> emissions | C/C |
| C | Landsberg & Waring (1997) | ecology | Aboveground biomass / absorbed radiation (radiation-use efficiency) | C/R |
| C | Manzoni *et al.* (2012) | ecology | C allocated to growth / C con-sumed | C/C |
| C | Sinsabaugh *et al.* (2013) | ecology | C growth / C assimilation | C/C |
| C | Schwender *et al.* (2004) | biology | C converted into biomass / C sup-plied (*) | C/C |
| C | Lutz *et al.* (2007) | ecology | Particle flux / surface Net PP | C/C |
| C | Delucia *et al.* (2007) | ecology | Net PP / Gross PP | C/C |
| C | Henson *et al.* (2012) | ecology | particulate organic carbon export / PP (*) | C/C |
| C | Spohn *et al.* (2016a) | ecology | Microbial C allocated to growth / C uptake | C/C |
| C | Devêvre & Horwáth (2000) | agronomy | C not mineralized / C decomposed | C/C |
| C | Chambers *et al.* (2004) | ecology | Net PP / Gross PP | C/C |
| C | De La Rocha & Passow (2007) | ecology | Exported PP / total PP (*) | C/C |
| C | Sinsabaugh *et al.* (2016) | ecology | Microbial growth / C assimilation | C/C |
| C | Keiblinger *et al.* (2010) | ecology | New biomass C / organic resource C consumed | C/C |
| C | Geyer *et al.* (2016) | ecology | Microbial growth / substrate up-take (*) | C/C |
| C | Domeignoz-Horta *et al.* (2020) | ecology | Microbial C allocated to growth / C uptake | C/C |
| C | Spohn *et al.* (2016b) | ecology | Microbial C allocated to growth / C uptake | C/C |
| C | Soares & Rousk (2019) | ecology | Microbial growth / (growth + res-piration) | C/C |
| C | Jenkins *et al.* (2007) | ecology | Gross photosynthesis / absorbed radiation | C/R |
| C | Tao *et al.* (2023) | ecology | Microbial C allocated to growth / C uptake | C/C |
| C | Yan *et al.* (2013) | agronomy | Δ soil organic C / Δ C inputs | C/C |
| C | Chazdon & Pearcy (1986) | biology | Intermittent photosynthetic C gain / predicted C gain | C/C |
| C | Dijkstra *et al.* (2011) | ecology | C allocated to growth / substrate C uptake | C/C |
| C | Hawkins & Bayne (1985) | ecology | Net C absorption / C consumed | C/C |
| C | Xu *et al.* (2018) | ecology | Microbial C allocated to growth / C uptake | C/C |
| C | Tucker *et al.* (2013) | ecology | C allocated to growth / total C up-take | C/C |
| C | Geyer *et al.* (2019) | ecology | C allocated to growth / substrate C uptake | C/C |
| C | Wang *et al.* (2021) | ecology | C allocated to growth / substrate C uptake | C/C |
| C | Blagodatskaya *et al.* (2014) | ecology | C allocated to growth / substrate C uptake | C/C |
| C | Betts & Holland (1991) | ecology | C burial / (C burial + benthic res-piration) | C/C |
| W | Farquhar & Richards (1984) | agronomy | Aboveground growth / water tran-spired | C/W |
| W | Keenan *et al.* (2013) | ecology | C assimilation / water loss | C/W |
| W | Blum (2005) | agronomy | Production / water use (*) | C/W |
| W | Condon *et al.* (2004) | agronomy | C assimilation / water transpired | C/W |
| W | Blum (2009) | agronomy | Biomass yield / water used | C/W |
| W | Deng *et al.* (2006) | agronomy | Grain yield / precipitation | C/W |
| W | Lawson & Blatt (2014) | biology | C fixed / water transpired | C/W |
| W | Howell (2001) | agronomy | Crop yield / water use (*) | C/W |
| W | Condon *et al.* (2002) | agronomy | CO<sub>2</sub> assimilation / stomatal tran-spiration | C/W |
| W | Hatfield & Dold (2019) | agronomy | Biomass production / water used | C/W |
| W | Richards *et al.* (2002) | agronomy | Dry matter production / evapo-transpiration | C/W |
| W | Seibt *et al.* (2008) | ecology | C gain / water loss (*) | C/W |
| W | Sinclair *et al.* (1984) | agronomy | Biomass accumulation / water consumed (*) | C/W |
| W | Wallace (2000) | agronomy | Biomass production / water sup-plied | C/W |
| W | Beer *et al.* (2009) | ecology | C assimilation / stomatal conduc-tance | C/W |
| W | Penuelas *et al.* (2011) | ecology | C assimilation / stomatal conduc-tance | C/W |
| W | Hatfield *et al.* (2001) | agronomy | Yield / evapotranspiration | C/W |
| W | Chaves *et al.* (2007) | agronomy | C assimilation / stomatal conduc-tance | C/W |
| W | Field *et al.* (1983) | ecology | Photosynthetic capacity / transpi-ration | C/W |
| W | Kang & Zhang (2004) | agronomy | C gain / water loss | C/W |
| W | Davies *et al.* (2002) | agronomy | Fruit yield / water used | C/W |
| W | Monclus *et al.* (2006) | ecology | Biomass production / water con-sumption (*) | C/W |
| W | Saurer *et al.* (2004) | ecology | C gain / stomatal conductance | C/W |
| W | Raven (1985) | biology | Biomass / water uptake | C/W |
| W | Hubick *et al.* (1986) | agronomy | Dry matter production / water use | C/W |
| W | Frank *et al.* (2015) | ecology | C assimilation / stomatal conduc-tance | C/W |
| W | Kang *et al.* (2002) | agronomy | Grain yield / evapotranspiration | C/W |
| W | Karaba *et al.* (2007) | agronomy | Biomass production / water tran-spired | C/W |
| W | Van Der Sleen *et al.* (2015) | ecology | C assimilation / stomatal conduc-tance (*) | C/W |
| W | Medrano *et al.* (2015) | biology | Δ biomass / water consumed | C/W |

Overall, definitions of efficiency were the most consistent for C: i) virtually all studies were on ecology; ii) only two types of distinct definitions were used; iii) all definitions had the units of [C/C], and were thus also dimensionless; iv) no confounding factor was used for efficiency, such as yield only. At the same time it is also only for C that we have an efficiency defined not only for use of C, but also of retention/export of C.

Definitions of efficiency for W were somewhat consistent, with all definitions having the units of [C/W] (but thus also not truly dimensionless), and with three somewhat distinct definitions of use-efficiency that are still overall similar (i.e. roughly, water in, carbon out). Beyond this, for W the research fields are relatively spread out, with similar prevalence of ecology and agriculture.

Finally, studies of N efficiency were dominated by agricultural studies, and the definitions of efficiency for N were by far the most inconsistent: i) Some studies were not directly related to inputs, but rather to N content in the plant; ii) Most, but not all, of studies were related to the yield rather than the entire biomass; iii) Many studies defined inputs only via fertilization, i.e. only considering anthropogenic inputs; iv) Some studies used the delta of outputs, i.e. using outputs with fertilization minus outputs without it; v) Both units of [C/N] and [N/N] were used.

